# Single-molecule imaging of translating maternal mRNAs using ALFA-tag arrays in *C. elegans* embryos

**DOI:** 10.64898/2026.12.13.773767

**Authors:** Qi Geng, Takeshi Yoshikawa, William Zeng, Geraldine Seydoux

## Abstract

Recent advances in single-molecule imaging have enabled the visualization of translating mRNA molecules *in situ* using long epitope arrays. Repetitive arrays, however, can reduce mRNA levels, which complicates analyses of transcripts expressed from endogenous loci. Here, we design shorter ALFA-tag arrays (4x, 8x and 12x) and compare them to a 7xHA array knocked into the maternal mRNA *zif-1* to detect translation sites in *C. elegans* embryos. ALFA-tag arrays detected translation sites with higher sensitivity and lower background than HA, with 8 repeats being sufficient for maximal detection with minimal effects on mRNA levels. In two-cell embryos, *zif-1* translation was prominent in the anterior blastomere AB and largely silent in the posterior blastomere P_1_, except for rare transcripts (<1%) that appeared to activate translation prematurely. Using live imaging and translation inhibitors, we estimated an elongation rate of 1.8 aa/sec and an initiation rate of one event per ~60 sec at peak translation. Consistent with reports in mammalian cells, translating *zif-1* mRNAs were on average more extended than silent mRNAs. We conclude that short ALFA-tag arrays provide a means to measure ribosome density and translation kinetics of endogenous maternal mRNAs in individual blastomeres of living embryos.

## INTRODUCTION

Before zygotic genome activation, embryos rely on translational control of maternal mRNAs to regulate gene expression. For example, in early *C. elegans* embryos, translation is regulated by maternally-provided RNA-binding proteins that become polarized along the anterior-posterior axis in the zygote. Asymmetric inheritance of these proteins patterns the translation of cell fate regulators that diversify the fates of embryonic blastomeres. Embryos thus offer a rare opportunity to study translational repression and activation in a native context, where ON and OFF states are established by endogenous regulators in neighboring cells. Ribosome profiling of synchronized embryos (Shukla *et al*., 2025) has revealed considerable diversity in translation timing and efficiency among the thousands of maternal transcripts present in early *C. elegans* embryos, but these measurements are averaged across multiple blastomeres and thus cannot report on spatial specificity. Addressing this gap requires methods that visualize translation *in situ*. SINAPS (Single-molecule Imaging of Nascent Peptides) enables visualization of translating mRNA molecules with single-molecule resolution *in vivo*. SINAPs methods use an epitope array, typically inserted at the N-terminus of the protein of interest, to visualize nascent peptides emerging from polysomes (Morisaki *et al*., 2016; Pichon *et al*., 2016; Wang *et al*., 2016; Wu *et al*., 2016; Yan *et al*., 2016). The array on each nascent peptide is recognized by a cognate antibody coupled to a fluorophore. Multiple copies of nascent peptides produced from a single mRNA molecule engaged with multiple ribosomes (polysome) further amplify the signal, which appears as bright fluorescent puncta colocalized with RNA (Fig. 1A). Combined with quantitative image analyses and drugs that interfere with translation, SINAPS analyses can reveal not only the cellular location of translating mRNAs, but also the density of ribosomes per mRNA molecule which can be used to estimate initiation and elongation rates (Morisaki *et al*., 2016; Wu *et al*., 2016; Yan *et al*., 2016; Lamberti *et al*., 2026).

**Figure 1.**
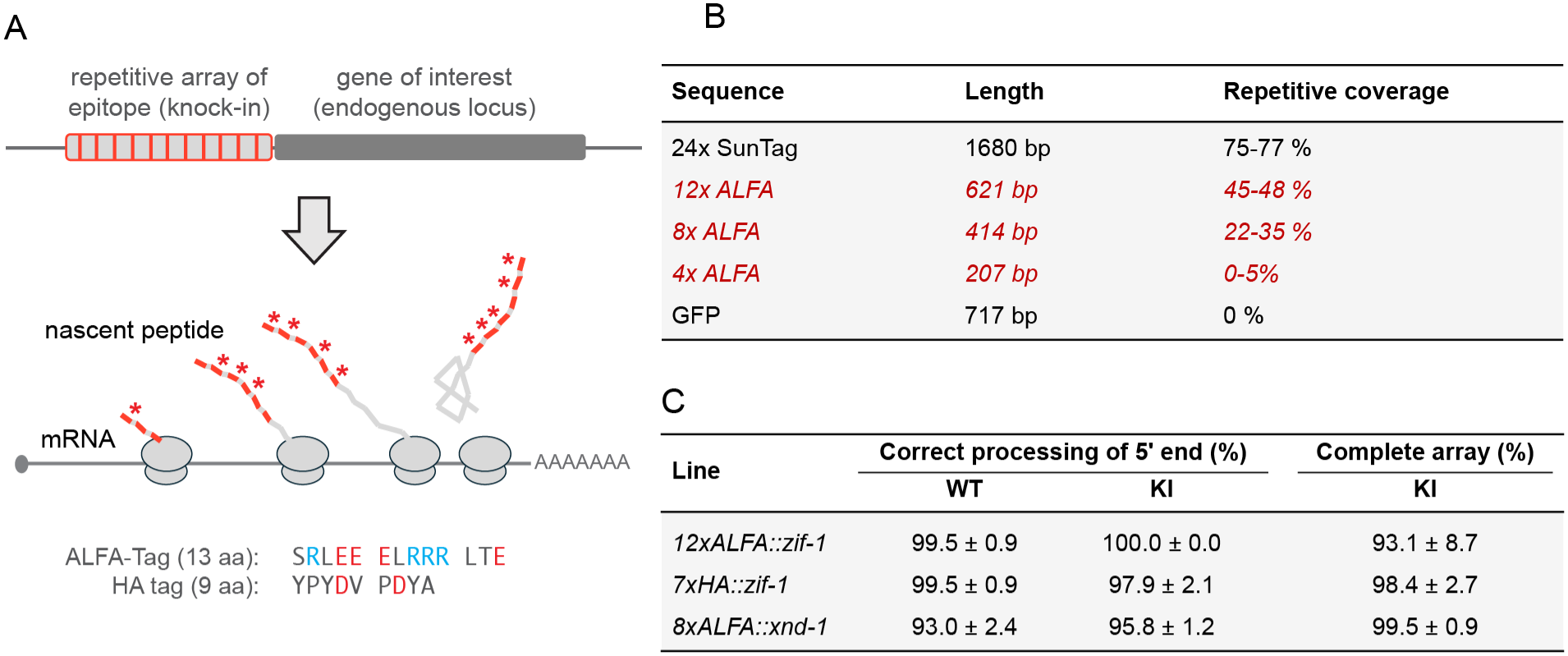
Design and verification of ALFA-tag array knock-ins. (A) Schematics showing the epitope array inserted at the N-terminus of the ORF of interest. The coding sequence following the epitope array allows for several ribosomes to express the array from the same transcript, multiplying the number of exposed epitopes per mRNA molecule. Amino-acid sequences of single-copy ALFA and HA tags used in this study are shown below. Negatively charged amino acids are shown in red, the positively charged shown in blue. (B) Comparison of length and repetitiveness of the arrays used in this study. 24xSunTag as a reference can only be optimized to 75-77% repetitiveness by our algorithm. GFP is shown as a non-repetitive reference. ** Repetitiveness was calculated as the percentage of DNA sequence covered by repetitive subsequences that are ≥ 8 nt. Ranges show the repetitiveness of the top six candidates from the optimization output (see Methods). (C) Nanopore sequencing results showing the number of reads with the correct 5’ end processing comparing wild-type controls and tagged strains, and the number of read containing the full expected complement of epitope repeats.

Early versions of SINAPs used large (~24x) arrays of the SunTag epitope (Tanenbaum *et al*., 2014). SunTag arrays interfere with transcription, an effect that can be mitigated using highly expressed reporters (Misiaszek *et al*., 2026), but which reduces their utility for analyzing endogenous transcripts (Chen *et al*., 2024; van der Salm *et al*., 2025). In *C. elegans*, a 24X SunTag array was shown to be silenced in the germline preventing analysis of maternal mRNAs. More recently the smaller (13aa) ALFA-tag has emerged as an alternative to SunTag (Götzke *et al*., 2019). Bellec *et al*., 2024 introduced the ALFA array for nascent peptide detection, using 32 repeats on an *Ilp4* transgene in the *Drosophila* embryo and 12 repeats knocked into *DYNC1H1* in HeLa cells. ALFA-tag arrays have also been used in the context of reporters in zebrafish embryos to measure elongation and initiation rates using a 32x array (Bellec *et al*., 2026), and to visualize translation sites in primordial germ cells using a 19x array (Wegner *et al*., 2026). A systematic comparison in cultured cells found that an 18xALFA spaghetti monster perturbed transcript number and half-life less than SunTag or HA arrays and produced brighter translation sites (Misiaszek *et al*., 2026). In *C. elegans*, ALFA-tag has been used as a one- or two-copy tag for detection of mature proteins (Igreja *et al*., 2022; Quintin *et al*., 2025; Topalidou and Lehrbach, 2026; van der Salm *et al*., 2026) and was recently used by our group to visualize translation of the maternal mRNA *xnd-1* using an 8x array (Simmons *et al*., 2026).

In the present study, we directly compare the performance of ALFA-tag arrays (4x, 8x, and 12x) and a 7xHA array to analyze the translation dynamics of a maternal mRNA in *C. elegans. zif-1* codes for a short-lived subunit of an E3 ubiquitin ligase, making it an ideal target to visualize translation sites as mature ZIF-1 molecules are quickly degraded after their release from ribosomes (Simmons *et al*., 2026). *zif-1* mRNA is delivered to zygotes as a translationally silent maternal mRNA that becomes activated in polarized zygotes and continues to be translated in the AB blastomere of 2-cell embryos (Simmons *et al*., 2026). Consistent with the findings of Misiaszek et al., 2026 in mammalian cells, we find that ALFA-tag outperforms HA to detect translation sites and can be used to estimate rates of translation initiation and elongation. Our observations also reveal that translational repression is not absolute and allows for rare transcripts to be translated in cells where >99% of transcripts are repressed.

## RESULTS

### CRISPR knock-in strategy and nanopore verification

To design ALFA-tag arrays optimized for expression in *C. elegans*, we selected for DNA sequences that (1) exclude codons with <10% usage frequency; (2) minimize repetitiveness by using synonymous codons; and (3) avoid splicing and piRNA sites using the prediction tools pirScan (Wu *et al*., 2018) and AUGUSTUS (Stanke and Morgenstern, 2005) (Fig. 1B and Methods).

Each array was inserted at the N-terminus of the *zif-1* open-reading frame using the same site used to insert the 7xHA array (Simmons *et al*., 2026), and homozygous strains were established. To check if the arrays were efficiently incorporated in mature transcripts, we used nanopore long-read sequencing to examine the transcriptome of early embryos collected from the following strains: wild-type (N2), *12xALFA::zif-1, 7xHA::zif-1* and a previously constructed strain where the 8XALFA-tag array was inserted into a different locus *xnd-1* (Simmons *et al*., 2026). The sequencing results confirmed that the full complement of ALFA repeats were present in *zif-1* and *xnd-1* transcripts, and that presence of the array did not affect cis-splicing accuracy nor trans-splicing of the splice leader SL1 (Fig. 1C, Fig. S1).

### Benchmarking the performance of 4x, 8x, and 12xALFA-tag arrays in fixed embryos

To compare the detection sensitivity afforded by the ALFA and HA arrays, we co-stained embryos for *zif-1* mRNA using single-molecule *in situ* fluorescence hybridization (smFISH) and ZIF-1 protein using nanobodies against ALFA-tag or HA (Fig. 2B). 2-cell embryos in which both blastomeres (AB and the P_1_) are in mitotic prophase were selected for quantification and processed using a custom analysis pipeline that captures full-volume z-stack images of the entire embryo (Methods). Total mRNA counts in AB were within 91%, 94%, and 81% of wild-type for 4xALFA, 8xALFA, and 7xHA, respectively, but dropped to 70% in 12xALFA, suggesting that increased copy number of the ALFA-tag can interfere with mRNA levels, although not as severely as observed with 24xSunTag (Fig. 2C; Fig. S2C,D).

**Figure 2.**
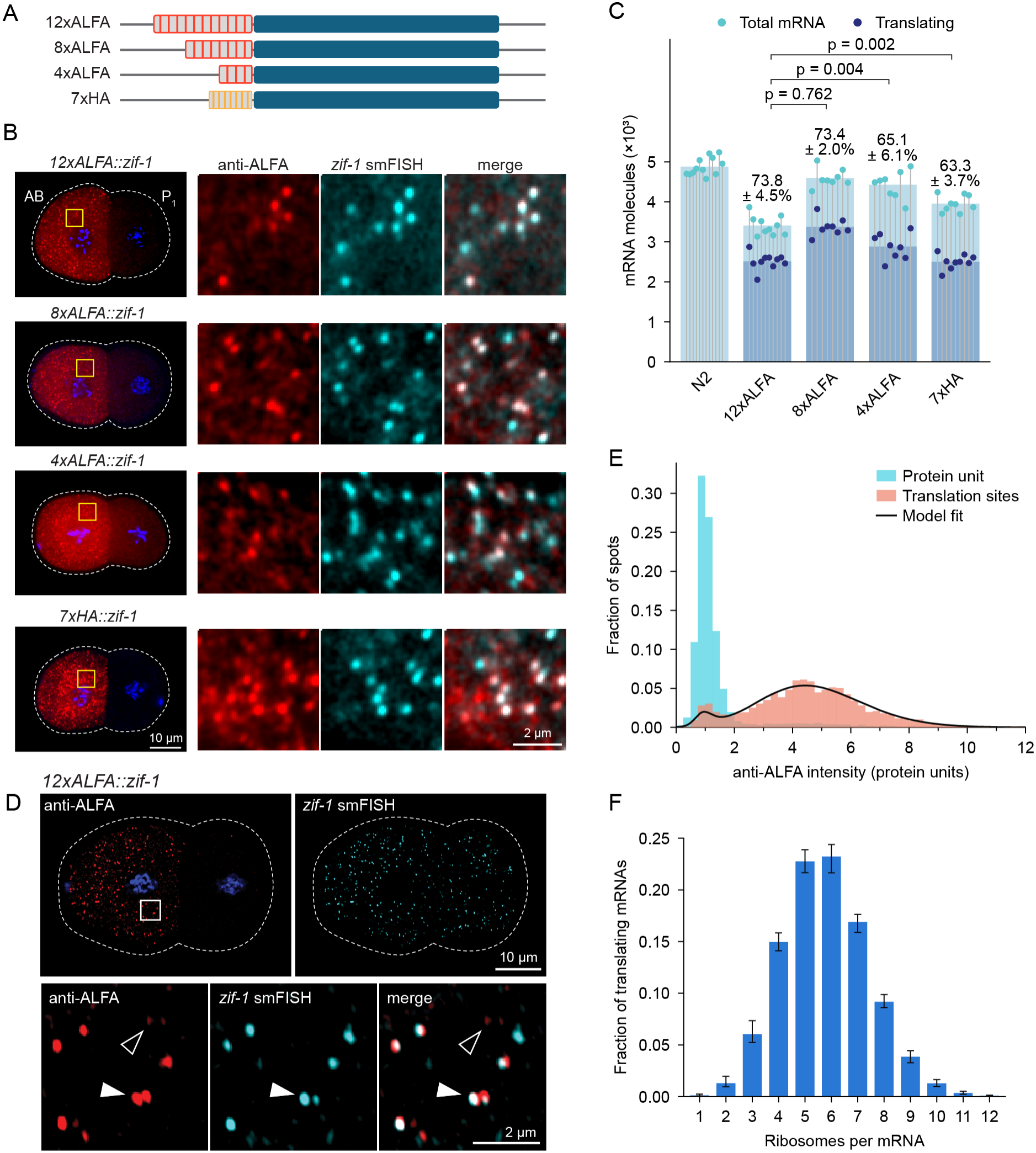
Benchmarking ALFA-tag arrays for detecting zif-1 translation sites in fixed embryos. (A) Schematic showing the 4 tagged versions of *zif-1* examined in this study. (B) Photomicrographs of two-cell embryos expressing the indicated tagged fusions and stained for the ALFA or HA tags and *zif-1* mRNA. Each image is a single confocal z-slice, and dashed lines outline the embryo. AB and P_1_ are the anterior (left) and posterior (right) blastomeres, respectively. Yellow boxes are enlarged at right. Scale bars, 10 µm and 2 µm. (C) Graph showing the number (in thousands) of total (light blue dots) and translating (dark blue dots) *zif-1* mRNA molecules. Each line represents a single AB blastomere. Values above the bars are the average percentage of translating mRNAs (mean ± SD). N = 12 (N2), 10 (12xALFA), 8 (8xALFA), 8 (4xALFA) and 9 (7xHA) embryos from 2 independent slides for each genotype. Brackets are marking comparison of translating percentage, 12xALFA vs each other tagged line (two-sided Mann–Whitney U test, Holm-corrected over three comparisons). Comparison of total mRNA per embryo to N2: 12xALFA, p < 0.001; 8xALFA, p = 0.0096; 4xALFA, p = 0.0082; 7xHA, p < 4.3 × 10^−4^ (two-sided Mann–Whitney U, Holm-corrected over four comparisons). (D) Photomicrograph showing a single Z stack of a 2-cell embryo expressing *12xALFA::zif-1* with inset showing colocalization of protein and RNA spots. (E) Graph showing the distribution of ALFA spot intensities in AB blastomeres expressing *12xALFA::zif-1*. ALFA spots that did not overlap with *zif-1* mRNA are indicated in blue – the peak intensity of that distribution was used to calculate the intensity of one protein unit. ALFA spots that colocalize with RNA are indicated in orange. The black line is the fitted model’s predicted distribution for translation sites including a small peak on the left due to the chance colocalization between free protein and non-translating mRNAs. Data are pooled from six embryos. (F) Graph showing the distribution of ribosomes per translating *zif-1* mRNA (p_n_) in AB blastomeres from the model fit shown in panel E. Error bars, 95% bootstrap confidence intervals (see Method). n = 2,596 translating mRNAs from six embryos (see Fig. S2F).

Consistent with the known *zif-1* translation pattern, we detected many translation sites (co-localized anti-ALFA and smFISH puncta) in the anterior blastomere AB and much fewer in the posterior blastomere P_1_. We detected protein puncta on 65% of mRNA molecules in AB using 4xALFA and 7xHA, and on 73% of mRNA molecules using 8xALFA and 12xALFA, suggesting that saturation detection of translation sites can be achieved with as few as 8 copies of ALFA-tag (Fig. 2B, 2C).

Most ALFA-tag puncta co-localized with mRNA in 2-cell embryos (Fig. S2A). In contrast, a significant number of HA puncta did not appear to overlap with RNA. These puncta could represent mature protein released from polysome or non-specific background staining. Consistent with the latter, the anti-HA antibody also yielded positive puncta in wild-type control samples, indicating background cross-reactivity. In contrast, the anti-ALFA nanobody showed no reactivity in wild-type controls (Fig. S2A, S2B).

We conclude that ALFA-tag outperforms HA in fixed samples, achieving both higher detection sensitivity and lower background, and that 8 repeats of ALFA-tag are sufficient to saturate translation sites.

### Ribosome density per mRNA

To estimate ribosome density per mRNA molecule, we first used the 12xALFA array to estimate the fluorescence intensity of a single peptide by measuring ALFA-tag intensity on puncta not colocalized with mRNA. As expected, the intensity of this “single protein” sub-population of puncta was narrowly distributed, and above background noise level measured in P_1_ cytoplasm (Fig. 2E). For each cell examined, we defined the peak intensity of this sub-population as corresponding to one protein unit standard. Comparing the intensity of each translation site in the same cell relative to this standard, we estimated the average ribosome density per mRNA to be 5.78 ± 1.66 (data combined from 6 cells). A median of 6 ribosomes, or an upper-range value of 10, per zif-1 transcript yields a ribosome spacing of ~350 nt or ~210 nt, respectively (Fig. 2E,F, Fig. S2,F). These estimates are within the range (~200-400 nt) reported for mammalian cells (Morisaki *et al*., 2016; Wu *et al*., 2016; Yan *et al*., 2016; Lamberti *et al*., 2026).

### Non-translating mRNAs appear more compacted on average than translating mRNAs

Observations in tissue culture cells have shown that mRNAs undergoing translation adopt a more extended configuration compared to translationally silent mRNAs (Adivarahan *et al*., 2018; Khong and Parker, 2018). To examine this, we designed smFISH probes to target the 5’ and 3’ ends of the *12xALFA::zif-1* transcript and measured the distance between each spot using Airyscan microscopy (Fig. 3A). As a control, we measured the apparent distance between a Cy3- and Cy5-labeled probe set targeting the same region of the *zif-1* transcript. We found that non-translating mRNAs in P_1_ blastomeres exhibited on average a size range (57 ± 34 nm) similar to the single probe control (51±31), consistent with a compact conformation (Fig. 3C). Translating mRNAs in AB, in contrast, exhibited a broad range of apparent sizes. On average, translating mRNAs in AB appeared more expanded than non-translating mRNAs in P_1_ (92 ± 43 nm vs 57 ± 34 nm). Interestingly, the pool of non-translating mRNAs in AB fell into an intermediate range between translating in AB and non-translating in P_1_ (77 ± 44). This observation is consistent with at least some of the non-translating mRNAs corresponding to “false negatives”: translating mRNAs with only a few ribosomes that have not yet finished translating the array and thus do not yet expose sufficient ALFA-tag copies for detection (Fig. 3C). We note that because we measured the 5’-3’ distances in X-Y, some of the translating pairs in AB that appear to have low values may have been oriented vertically leading to an underestimation of their length.

**Figure 3.**
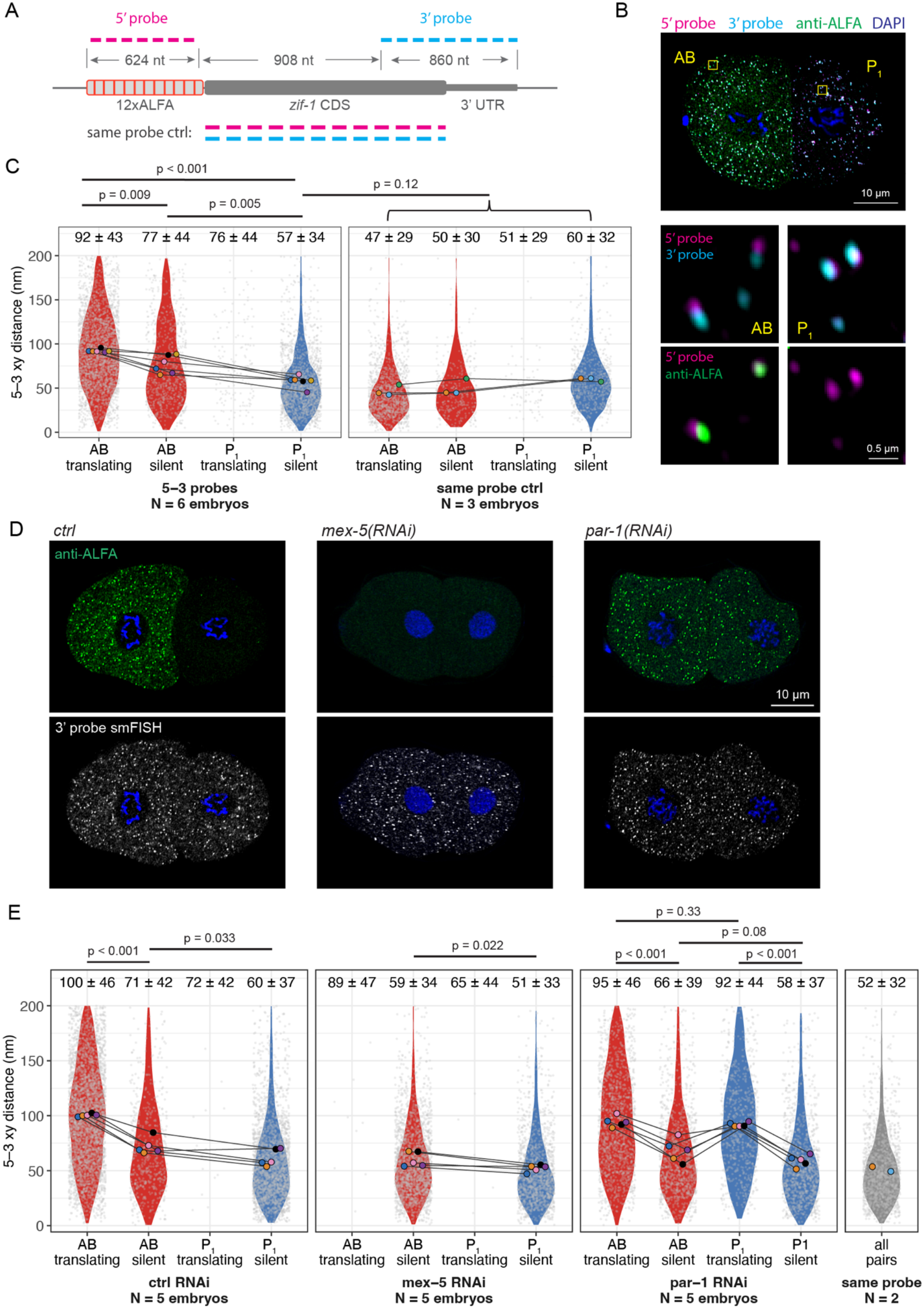
Translationally silent *zif-1* mRNA molecules are more compact than translationally active *zif-1* mRNA molecules. (A) Schematics showing smFISH probe sets on *12xALFA::zif-1*. The 5’ probe set (magenta) covers the 12×ALFA coding region (624 nt). The 3’ probe set (cyan) covers a portion of the *zif-1* CDS and the 3’ UTR (860 nt). The same-probe control consists of a probe against the *zif-1* CDS labeled in two colors. (B) Photomicrographs of a Airyscan single Z-slice of a two-cell embryo expressing *12xALFA::zif-1* stained with the 5’ probe (magenta), 3’ probe (cyan), anti-ALFA (green) and DAPI (blue). Boxed regions (in AB and P1) are enlarged below. Top row, 5’ and 3’ probes. Bottom row, 5’ probe and anti-ALFA. Scale bars, 10 µm and 0.5 µm. (C) Violin plots showing the distribution of the x-y distance between paired 5’ and 3’ smFISH spots in two-cell embryos. Each dot corresponds to a 5’ and 3’ probe pair. A pair was scored as translating when an anti-ALFA spot colocalized with either the 5’ or 3’ probe. Translating pairs in P1 were too few to show violin plot. Numbers above each group are mean ± SD (nm). 5’-3’ probes: N = 6 embryos. Same-probe control: N = 3 embryos. Two-sided Welch’s t-test on per-embryo means. (D) Photomicrographs of airyscan, single z-slice images of two-cell embryos expressing *12xALFA::zif-1* after control, *mex-5* or *par-1* knock-down by RNAi. Embryos were oriented using the polar body (anterior) to the right. Scale bar, 10 µm. (E) Violin plots showing the distribution of the x-y distance between paired 5’ and 3’ smFISH spots in two-cell embryos after control, *mex-5* or *par-1* knock-down by RNAi. Same-probe control: all pairs pooled (N = 2 embryos). N = 5 embryos per RNAi condition, from two independent experiments.

MEX-5 is an RNA-binding protein required to activate *zif-1* translation (Oldenbroek *et al*., 2012). During embryo polarization, MEX-5 becomes restricted to the anterior half of the zygote by PAR-1 (Griffin, Odde and Seydoux, 2011). Knocking down *mex-5* by RNAi eliminated *zif-1* translation and led to compaction of *zif-1* transcripts in both AB and P_1_. Knocking down *par-1* by RNAi caused *zif-1* to be translated in both cells, with each cell exhibiting similar expanded ranges for translating *zif-1* mRNAs and compacted ranges for silent mRNAs (Fig. 3D,E). These observations confirm that the different mRNA sizes correlate with translation status. We conclude that, as reported in mammalian cells, translationally repressed mRNAs appear more compacted on average than translating mRNAs.

### Quantification of ribosome kinetics by live-cell imaging

To visualize translation sites in live embryos, we generated a transgenic reporter strain that expresses the ALFA-tag nanobody fused to mStayGold (NbALFA::mSG) under the control of the germline-specific *mex-5* promoter (Methods). NbALFA::mSG accumulated in the cytoplasm and in nuclei of early embryos. After generating animals homozygous for both the *NbALFA::mSG* transgene and *12xALFA::zif-1*, we observed bright spots of mStayGold fluorescence above the cytoplasmic signal. Timelapse imaging of zygotes through the 2-cell stage revealed that NbALFA foci first appear in the cytoplasm of zygotes at nuclear envelope breakdown (NEBD) and increase linearly through the first cell division, reaching a plateau in both foci density and average foci intensity 9-14 min after NEBD. These observations suggest that *zif-1* translation initiates at mitotic onset in zygotes and reaches a steady state in AB by the 2-cell stage (Fig. 4A–C)

**Figure 4.**
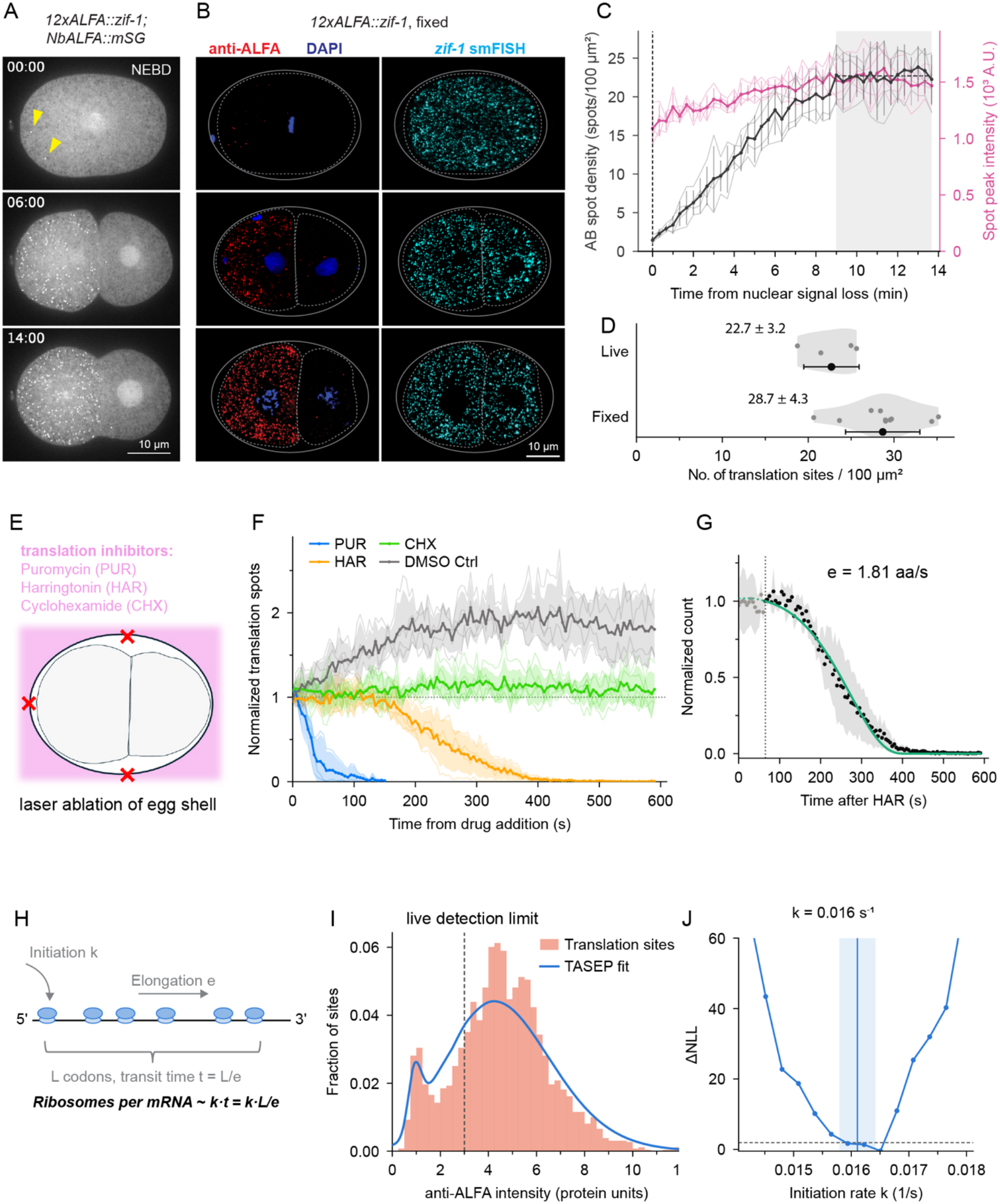
*zif-1* translation dynamics in living embryos. (A) Photomicrographs of a live embryo expressing *12xALFA::zif-1* and *NbALFA::mSG*. Frames are shown at 0 min (nuclear envelope breakdown, NEBD, in the zygote), 6 min after NEBD (cytokinesis) and 14 min after NEBD (two-cell stage). Yellow arrowheads, the earliest translation sites, observed at NEBD. Scale bar, 10 µm. (B) Photomicrographs of *12xALFA::zif-1* embryos fixed at stages similar to those in A and stained with anti-ALFA (red), *zif-1* smFISH (cyan) and DAPI (DNA, blue). Lines outline the embryo and its cells. Scale bar, 10 µm. (C) Graph showing the density (black, left y axis) and peak intensity (magenta, right y axis) of translation sites in one focal plane of live AB blastomeres, as a function of time from loss of the nuclear signal (NEBD; t = 0, dashed vertical line). Frames were taken every 20 s. Thick lines, mean; error bars, SD; thin lines, individual embryos (n = 4, from three imaging days). Grey band, plateau window (9–14 min); dashed horizontal line, plateau density, 22.7 ± 3.2 spots per 100 µm^2^ (mean ± SD). (D) Graph comparing the density of translation sites in live versus fixed AB blastomeres. Live values were taken from the plateau shown in panel (n= 4 embryos) (C). Fixed values were taken from the middle z-slice from two-cell stage embryos (n = 10 embryos). Gray points, individual embryos. Black dot and bar, mean ± SD. (E) Schematic showing placement of laser puncture of the egg shell of 2-cell embryos for drug delivery. (F) Graph showing the number of translation sites in AB after laser puncture at t = 0 in medium containing PUR (n = 3 embryos), HAR (n = 4), CHX (n = 5) or DMSO (n = 4), as depicted in E. The count of each embryo is normalized to its first frame (10 s before drug addition); dotted line, 1. Frames were taken every 5 s. Thin lines, individual embryos; thick lines and shading, mean ± SD. (G) Graph showing run-off of translation sites after HAR addition. Dots, mean count normalized to the frame at 65 s after HAR addition (dotted line; n = 4 embryos); grey band, SD. Black dots were fitted, grey dots were not. Green line, best fit of a ribosome run-off model (10-codon ribosome footprint; sites detected when carrying ≥ 3 ribosomes). A lag of 35 s between drug addition and the block of initiation, estimated from the PUR response, accounts for drug penetration into the embryo. Best-fit elongation rate e = 1.81. (H) Schematic of how initiation and elongation set the number of ribosomes per mRNA. (i) Intensity distribution of translation sites in fixed two-cell embryos, in protein units, and the distribution predicted by the TASEP model with constant initiation at k = 0.0161 s^−1^ (blue). Dashed line, ~3 protein units: the lowest intensity detected in live imaging, estimated from the 21% lower density of translation sites in live than in fixed embryos (D). (j) Likelihood profile of the initiation rate k. The ribosome-number distribution of translating *zif-1* mRNAs was modeled by a TASEP with constant initiation rate k, elongation rate e = 1.81 aa s^−1^ (from G) and a 10-codon ribosome footprint, and fitted to the intensities in I. ΔNLL, the negative log-likelihood relative to its minimum, over n = 2,596 translation sites from six embryos. Vertical line, maximum-likelihood estimate, k = 0.0161 s^−1^ (one initiation every 62 s); shading, 95% confidence interval (0.0158–0.0164 s^−1^; ΔNLL < 1.92, dashed line).

Examination of fixed embryos confirmed that *zif-1* translation initiates in the anterior cytoplasm of zygotes in mitosis (Fig. 4B). By comparing foci density in live and fixed embryos at the same stage (two-cell embryos in prophase), we calculated that 21% fewer translation sites are detected in live embryos compared to fixed embryos (Fig. 4D). In fixed samples, the 21% lowest intensity translation spots have three or fewer ribosomes, suggesting that under our imaging conditions, live analyses only detect translation spots with three or more ribosomes exposing the ALFA-tag (Fig. 4I).

To confirm that the NbALFA::mSG spots correspond to translation sites, we examined the effect of drugs that interfere with translation. As expected, we found that puromycin (PUR), which releases nascent peptides from elongating ribosomes, caused NbALFA::mSG spots to disappear within one minute. In contrast, cycloheximide (CHX), which prevents ribosome translocation, caused the NbALFA::mSG spots to remain at constant density and intensity throughout the 10 minute imaging period. Harringtonine (HAR) is a specific inhibitor of translation initiation and, as expected, led to a gradual decrease in NbALFA::mSG spots over ~5 minutes, as elongating ribosomes ran off the *zif-1* transcripts (Fig. 4F) (Nathans, 1964; Fresno, Jiménez and Vázquez, 1977; Schneider-Poetsch *et al*., 2010; Wang *et al*., 2016; Yan *et al*., 2016).

Taking into account our estimates for ribosome density distribution on *12xALFA::zif-1* transcripts from fixed samples (Fig. 2E,F) and the detection limit of live imaging (Fig. 4D,I), we fitted the decay of translation sites in response to HAR to a population-based survival rate model (see Methods) and derived an average ribosome elongation rate of 1.81 aa/sec (Fig. 4G). Assuming that *zif-1* translation reaches steady-state by the 2-cell stage (Fig. 4C), we estimated an initiation rate of 0.016 sec^-1^, or 1 event per 62 sec (Fig. 4I,J). By comparison, mammalian cell estimates for elongation rates range from 3.1-5.6 aa per sec (Misiaszek and Chao, 2026) and initiation rates from 1-2 events per min (Morisaki *et al*., 2016; Wu *et al*., 2016; Yan *et al*., 2016; Lamberti *et al*., 2026). Based on these analyses, we conclude that the NbALFA::mSG spots detected by live imaging are likely to correspond to polysomes assembled on *zif-1* mRNA and that translation initiation rates are similar in *C. elegans* embryos (20 °C) to those reported for mammalian cells (37 °C), although rates may be slightly slower, but these conclusions require further investigation.

### Rare, translated transcripts can be detected before translation onset

*zif-1* translation is inhibited by translational repressors that bind to the *zif-1* 3’ UTR to block translation in oocytes, early zygotes and pre-division P blastomeres (Guven-Ozkan *et al*., 2010; Oldenbroek *et al*., 2012; Simmons et al., 2026). As expected, we observed many more translating *zif-1* transcripts in AB compared to P_1_ (Fig. 2B,C). However, we reproducibly observed rare *zif-1* translation spots in P_1_ cytoplasm. We observed translation sites in 10/10 fixed (pre-NEBD prophase) P_1_ blastomeres at frequencies ranging from 0.2 to 1.5% for an average of 0.62% ± 0.39% (Fig. 5A). We also observed rare translating *zif-1* transcripts in zygotes before NEBD, but these were seen in only 8 of 12 pre-NEBD zygotes examined, for an average of 0.016% ± 0.015% translating mRNAs (Fig. 5A, Fig. S3A,B). The “leaky” translation spots were similar in brightness to translation spots in AB (Fig. 5C), suggesting a similar ribosome density.

**Figure 5.**
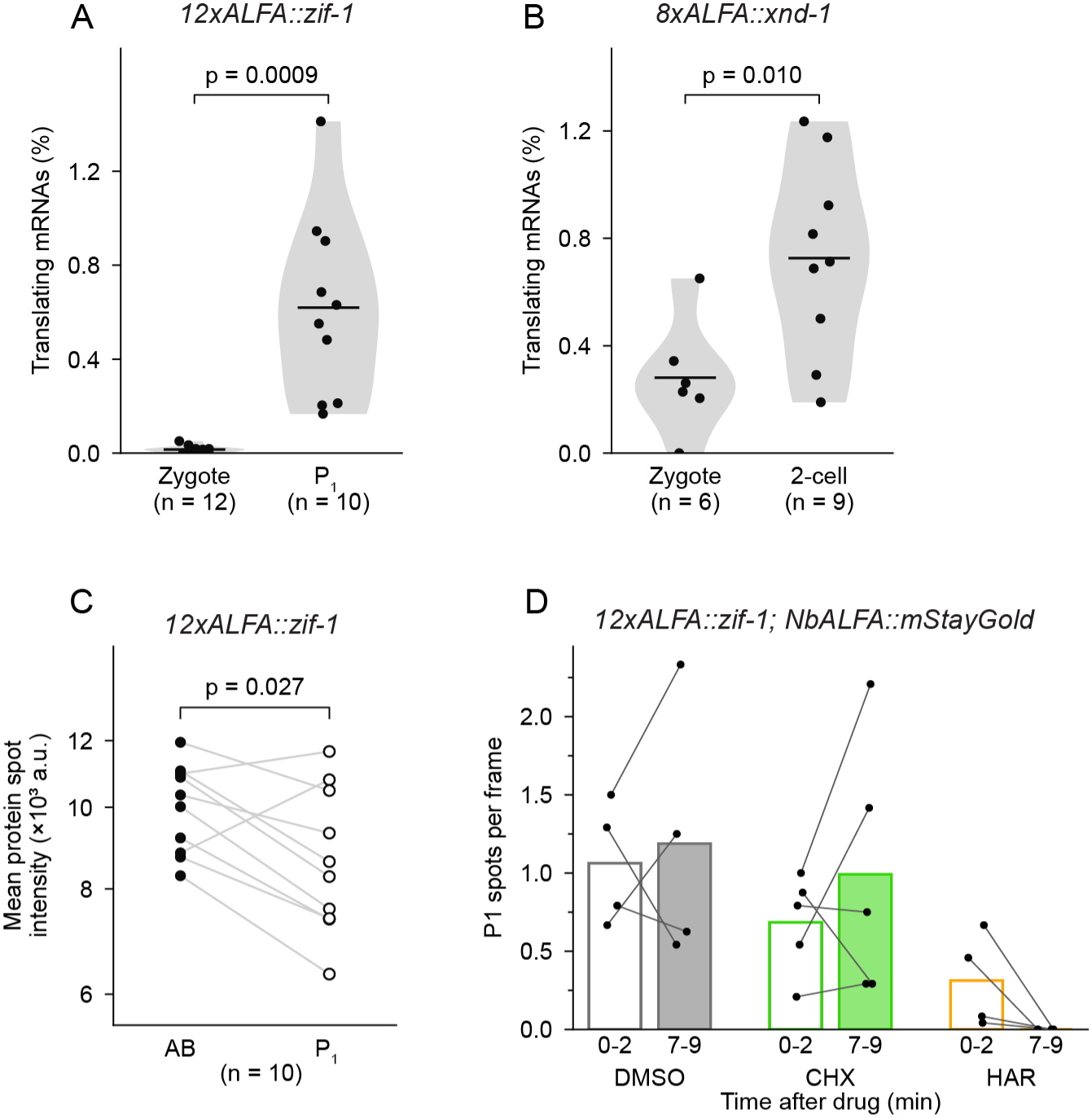
Rare mRNAs escape translational repression. (A and B) Graphs showing percent of *zif-1* or *xnd-1* transcripts that are translating in the cells indicated. Each dot represents a single embryo. Two-sided Welch’s t-test, p = 0.0009. (B) Graph showing intensities of *12xALFA::zif-1* spots in AB versus P1 in 2-cell embryos (n = 10, values from same embryos are linked by lines). Filled circles, AB; open circles, P1. Y-axis: mean intensity of translation sites in log scale. Two-sided Wilcoxon signed-rank test on log ratios, p = 0.027. (D) Graph showing the average number of translation sites observed in a single Z-slice per time frame in the P1 blastomeres of live embryos exposed to DMSO, cycloheximide (CHX) or harringtonine (HAR). Spots per frame were averaged over a period of 2 minutes immediately following drug addition (minutes 0-2) and 7 minutes following drug addition (minutes 7–9). All spots disappeared upon HAR treatment indicating that the spots represent elongating ribosomes.

We could also observe rare *zif-1* translation spots in P_1_ in live embryos expressing *12xALFA::zif-1* and NbALFA::mSG. Like their counterparts in AB, NbALFA::mSG spots in P_1_ disappeared upon treatment with harringtonine, but not cycloheximide (Fig. 5D), confirming their identity as translating mRNAs.

To explore whether leaky, premature translation is unique to *zif-1*, we examined another transcript tagged with an 8xALFA array. XND-1 is translated from maternal mRNA starting in 8-cell embryos (Simmons *et al*., 2026). We observed rare translation spots of *8xALFA::xnd-1* in 2-cell embryos (0.73% ± 0.16%) and in zygotes (0.28% ± 0.21%) (Fig. 5B, Fig. S3C,D). We conclude that rare maternal transcripts escape translational repression and begin translation prematurely.

## DISCUSSION

In this study, we demonstrate that ALFA-tag arrays can be used to study the translation dynamics of maternal mRNAs in *C. elegans* embryos with single molecule resolution. Our observations provide estimates for rates of translation initiation and elongation in *C. elegans*, support a correlation between translational repression and mRNA compaction, and suggest that translational repression is not absolute and allows for rare transcripts to undergo multiple rounds of translation. We discuss each of these observations in turn.

### ALFA-tag as the preferred tag for analyzing translation dynamics of endogenous transcripts

The central trade-off in SINAPS technology lies with maximizing signal intensity and minimizing interference with mRNA production. Longer arrays recruit more fluorophores and increase sensitivity but are more likely to perturb transcription. We find that, although an 8xALFA-tag array, does not affect mRNA levels significantly, a 12x array reduces mRNA levels by 30%. This reduction, however, is much milder than that reported for 24xSunTag arrays which reduce transcript levels by >90% in *Drosophila* and are silenced in the *C. elegans* germline (Chen *et al*., 2024; van der Salm *et al*., 2025).

Comparisons of HA and ALFA arrays introduced at the same locus (*zif-1*) suggest that 8xALFA and 12xALFA provide similar levels of sensitivity for detection of translating *zif-1* mRNAs in 2-cell embryos and perform better than 7xHA. ALFA-tag is also preferable over HA because its corresponding nanobody results in essentially no background staining in embryos, allowing for the detection of single ZIF-1 protein molecules in the 12xALFA configuration. When tagging a new gene of interest, it will be important to consider: (1) the length of the CDS following the ALFA array (~500 aa for ZIF-1), since a longer CDS allows for loading of more ribosomes contributing to signal amplification; (2) the timing of translation onset, and clearance rate of mature protein from the cytoplasm (by degradation or transport to other cellular sites), since accumulation of mature protein in cytoplasm will interfere with translation site detection. It will be important to test ALFA-tag arrays on other transcripts to verify their performance.

### Measurements of translation initiation and elongation rates

To our knowledge, we report here the first estimates of ribosome density and translation initiation and elongation rates for an endogenous transcript in *C. elegans*. We estimate a median of 6 ribosomes per translating *zif-1* mRNA, corresponding to a 350 nt distance between ribosomes, which matches well the 200-400 nt spacing reported in mammalian cells (Morisaki *et al*., 2016; Wu *et al*., 2016; Yan *et al*., 2016; Lamberti *et al*., 2026). Estimates for rates of translation initiation and elongation are also on a similar scale as those reported for mammalian cells, if slightly lower: 1 initiation/min for *zif-1* vs. 1-2 initiation/min in mammalian cells, and 1.8 aa/s for *zif-1* vs 3.1-5.6 aa/s in mammalian cells (Morisaki *et al*., 2016; Wu *et al*., 2016; Yan *et al*., 2016; Lamberti *et al*., 2026). Higher translation rates (3.71–4.28 aa/s) were reported using FRAP in Drosophila (Chen *et al*., 2024).

It should be noted that our estimates are likely to be less accurate than estimates calculated in mammalian cells, which are based on direct imaging of individual mRNAs through several cycles of translation. In contrast, our measurements are based on population averages of ribosome loading and ribosome run-off after harringtonine treatment. The lower culture temperature (20 °C) used in our study compared to mammalian studies (37 °C) may also have impacted our measurements. It will also be interesting to compare translation rates across different transcripts and developmental stages.

Long-term (~80 min) examination in mammalian cells of mRNAs artificially tethered to the plasma membrane revealed that translation is not continuous (Livingston *et al*., 2023). Translationally active reporters were observed to alternate between short (~3.5 min) translationally silent periods and longer (~45 min) active “bursts” during which the transcripts underwent multiple rounds of translation before returning to a silent state. Because we only visualized nascent peptides and not mRNAs in our live imaging, we were not able to directly observe translational bursting. The ~30% of mRNAs that appeared silent in the AB blastomere could correspond to mRNAs that undergo a transient pause in translation or could represent mRNAs whose ribosomes have not yet elongated past the ALFA-tag array to produce sufficient peptides for detection. Examination of possible translational bursting in *C. elegans* will require methods that visualize both mRNAs and nascent peptides at the same time.

### Translational repression correlates with mRNA compaction; rare transcripts occasionally break through and are translated prematurely

Most (99%) *zif-1* transcripts were translationally silent in pre-NEBD P_1_ blastomeres. We routinely observed, however, rare translating transcripts in these cells, suggesting that the mechanisms that repress translation occasionally allow for rare transcripts to break through and initiate translation. “Breakthrough” transcripts were loaded with multiple ribosomes, at densities similar to those observed on transcripts in AB, and were sensitive to harringtonine treatment, confirming that ribosomes were actively elongating on these messages. These observations raise the possibility that inhibition of *zif-1* translation occurs at a step close to initiation, and that once a transcript is licensed for translation, multiple ribosomes can initiate translation. We do not know whether the translating events we observed in P_1_ are short-lived or maintained through the cell cycle.

Observations in mammalian cells have suggested that mRNAs adopt a more compact conformation under stress or drug-induced conditions that cause translational repression (Adivarahan *et al*., 2018; Khong and Parker, 2018). We found that compaction also correlated with translational repression under endogenous conditions: the 5’ and 3’ ends of translationally silent *zif-1* molecules were closer together on average compared to translationally active *zif-1* molecules. Translated mRNAs, however, exhibited a range of 5’ to 3’ distances smaller than predicted for fully extended molecules. These findings do not rule out the possibility that a closed-loop conformation may be required to initiate translation (Baymukhametov *et al*., 2023).

As expected, 5’ to 3’ distances were reduced, and translation was blocked, for all *zif-1* molecules upon depletion of the translation activator MEX-5. It will be interesting to explore how other translational regulators impact *zif-1* translation dynamics. Combined with the extensive genetic tools available in *C. elegans*, we anticipate that the ALFA-tag reagents we describe here will enable future studies to uncover the mechanisms that mediate translational regulation in embryos.

## MATERIALS AND METHODS

### *C. elegans* strains and maintenance

*C. elegans* strains were maintained at 20 °C on NNGM plates (IPM Scientific Cat#11006-548) seeded with OP50 E. coli (CGC) according to standard methods (Brenner, 1974), unless otherwise stated. Strains are listed in Table S1. Strains with a PHX strain designation were generated by SunyBiotech.

### CRISPR genome editing

The *zif-1* locus was tagged by an array of 4x, 8x, or 12x repeats of ALFA-tag at the N-terminus after the start codon following CRISPR protocols described in (Paix, Folkmann and Seydoux, 2017). Briefly, insert sequences were synthesized as gBlock DNA fragments (IDT) or plasmids (GenScript). PCR primers with 35-nt overhang (IDT) homologous to the N-terminus of endogenous *zif-1* were used to generate dsDNA repair template by PCR amplification (Phusion-HF Master Mix, ThermoFisher Scientific, F531L). Roughly 400-800 µL of total PCR reactions were gel purified through a single column (Takara, #740609.5) to produce 10 µL of eluate at a concentration of approximately 1.0-1.5 µg/ µL. This eluate was subsequently mixed with purified Cas9, crRNA and tracrRNA together with reagents targeting dpy-10 as a co-CRISPR marker and injected into the gonads of young adult N2 worms (Paix et al, 2017). 4-5 days post injection, roller F1 worms were singled from jackpot plates and genotyped for the expected insertion. For 8xALFA and 4xALFA insertion to zif-1, the VQR-Cas9 variant (Bell, Fu and Fire, 2016) that uses NGAG as PAM sequence were utilized. Guide sequences and repair template sequences are available in Table S1.

### RNAi

RNAi was performed by feeding as previously described (Timmons and Fire, 1998). RNAi clones were taken from the Ahringer RNAi library (Kamath *et al*., 2003, Source BioScience). Plasmids were purified (Qiagen, Cat#27104) and transformed into HT115 *E. coli* (CGC). Bacteria were grown for 5–7 h at 37 °C with 100 µg/mL ampicillin (Sigma-Aldrich), induced with 1 mM IPTG (Gold Biotechnology) for 30 min at 37 °C, concentrated by centrifugation and seeded on RNAi plates (NNGM with 50 µg/mL carbenicillin and 1 mM IPTG; IPM Scientific). Seeded plates were incubated overnight at room temperature before use. The empty vector L4440 (gift from Andrew Fire, Addgene plasmid #1654) was transformed in parallel with each RNAi clone and used as the control under the same conditions.

For *mex-5* and *par-1* knockdown (Fig. 3D,E), *12xALFA::zif-1* L4 hermaphrodites were transferred to control, *mex-5(RNAi)* or *par-1(RNAi)* plates and grown overnight at 20 °C to young adulthood before embryos were collected.

### Sequence optimization for ALFA-tag arrays

Two steps were used to generate ALFA-tag arrays:

(1) A custom script was run to sample a large number (e.g., 10,000) of possible synonymous DNA sequences based on input of desired amino acid sequence, excluding codons with <10% usage frequency according to the *C. elegans* preferred codon table (Nakamura, Gojobori and Ikemura, 2000). Sequences were ranked by the level of repetitiveness defined by the percentage of sequence covered by repetitive subsequences > 8 nt.

(2) Top candidate arrays with low repetitiveness were inserted in silico into *zif-1* and *xnd-*1 and checked by pirScan (Wu *et al*., 2018) for possible piRNA sites, and by AUGUSTUS (Stanke and Morgenstern, 2005) to exclude any sequence that might interfere with native splicing.

### Generation of the NbALFA::mSG transgenic strain

NbALFA::mSG (pTY041) was designed based on strain SUR109 (gift from Suzan Ruijtenberg) (van der Salm *et al*., 2026) and MD5016 (gift from Barbara Conradt) (Jiang *et al*., 2026) and was cloned into a plasmid with loxP sites flanking the NbALF::mSG gene. A mixture containing linearized NbALFA::mSG plasmid, 1 kb DNA ladder (Thermo Scientific, #10787026), a Cre-encoding plasmid (pMR547, Addgene #259344), and a fluorescent co-injection marker was injected into a strain containing the REC5 landing pad with loxP sites flanking a dominant-negative *sqt-1* mutant allele (Roller phenotype), and a hygromycin-resistant gene for selection (unpublished, gift from Sandeep Wontakal). Successful integrants were selected among non-Rollers. The transgenic strain was confirmed by genotyping PCR and sequencing.

### Nanopore sequencing

#### Library preparation and sequencing

Embryos were collected by bleaching synchronized gravid adults of N2, *12xALFA::zif-1, 7xHA::zif-1* and *8xALFA::xnd-1* grown at 20 °C, and total RNA was purified with the RNA Clean and Concentrator Kit (Zymo, #C1004-50). Three biological replicates were collected per strain. Barcoded cDNA libraries were prepared from total RNA with the PCR-cDNA Barcoding Kit (Oxford Nanopore Technologies, SQK-PCB114.24). The 12 libraries were pooled and sequenced on one R10.4.1 flow cell (FLO-PRO114M) on a PromethION for 72 h. Reads were basecalled and demultiplexed in MinKNOW with Dorado (super-accuracy model dna_r10.4.1_e8.2_400bps_sup@v5.2.0), and only reads passing the default quality filter (Q ≥ 10) were used.

#### Read processing and differential expression

Full-length reads were identified, oriented and trimmed with Pychopper (v2.7.10) and aligned to the *C. elegans* genome (WBcel235, Ensembl release 116) with minimap2 (v2.31, spliced mode, guided by annotated junctions). Gene-level counts were obtained with IsoQuant (v3.10.0). Differential expression of each knock-in strain versus N2 was tested with DESeq2 (v1.50.2) on genes with ≥ 10 reads in ≥ 3 samples, with Benjamini–Hochberg correction (adjusted p < 0.05).

#### Analysis of tagged transcripts

Reads of the tagged gene were realigned with minimap2 to the corresponding knock-in or wild-type mRNA sequence. A 5′ end was considered correctly processed when the 5′ UTR was preceded by an SL1 or SL2 trans-spliced leader or by an upstream exon, and incorrectly processed when it continued into upstream genomic sequence or another sequence. Array integrity was scored on full-length molecules spanning the entire tag, after collapsing PCR duplicates by unique molecular identifier (UMI); an array was considered complete when it carried no deletion ≥ 20 nt. Values are mean ± SD of the three biological replicates (Fig. 1C; Fig. S1).

### Simultaneous Immunofluorescence and smFISH

As described in (Simmons *et al*., 2026), embryos were dissected onto a slide coated with poly-L-lysine in egg buffer, freeze-cracked, and submerged in −20 °C methanol for a minimum of 20 minutes. Samples were rehydrated through a 1:1 mixture of 1xPBS and methanol into 1x PBS, followed by a brief rinse in PBSM (1x PBS + 5 mM MgCl_2_). Embryos were then fixed in 4% paraformaldehyde in PBSM for 10 minutes at room temperature, washed, then permeabilized for 10 minutes at room temperature in permeabilization buffer (PBSM, 0.1% Triton X-100, 5 mg/mL BSA, 10 U/mL SUPERase·In (ThermoFisher AM2694), 2 mM Ribonucleoside Vanadyl Complex (NEB S1402S, RVC). Slides were washed in PBSM and equilibrated in pre-hybridization buffer (10% formamide, 2x SSC, 5 mg/mL BSA, 10 U/mL SUPERase·In, and 2 mM RVC) for 30 minutes at room temperature. Simultaneous primary antibody binding and probe hybridization was performed by incubating slides for 3 hours with smFISH probes and primary antibody or nanobody in hybridization buffer (10% formamide, 2x SSC, 0.2 mg/mL Ultrapure BSA, 10% dextran sulfate (Sigma D8906), 1 mg/mL yeast RNA, 10 U/mL SUPERase·In, 2 mM RVC) at 37 °C in a humid chamber with samples protected by coverslips. smFISH probes were diluted to 200 nM. Anti-HA primary antibody (Cell Signaling) was diluted 1:100. Anti-ALFA FluoTag-X2 nanobody (Cedarlane, N1502-AT488-L, N1502-AF568-L, N1502-AB635P-L) was used at a 1:200 dilution. Coverslips were removed, and samples were washed 3x for 5 minutes each in pre-warmed 37°C wash buffer (10% formamide, 2xSSC). Slides were then incubated with Alexa Fluor 568 Goat Anti-Rabbit IgG (H+L) diluted in wash buffer at 1:2000 for two consecutive 20-minute periods at 37°C. Following three final 10-minute washes in 37°C 1x PBS, samples were mounted using Vectashield Vibrance with DAPI and sealed. smFISH probes were ordered from Biosearch Technologies or synthesized in house using oligo pools (IDT) labeled with Cy3 (Lumiprobe Cat#11020), Cy5 (Lumiprobe Cat#13020) NHS esters following protocols in (Scholl, Liu and Seydoux, 2024) adapted from (Gaspar, Wippich and Ephrussi, 2018). Probe sequences are listed in Table S2.

### Microscopy and imaging

#### Confocal microscopy

Z-stack images of embryos were acquired using an inverted Zeiss Axio Observer equipped with an iXon Life 888 EMCCD camera (Andor) or an upright Zeiss Axio Imager Z1 equipped with an ORCA-Fusion BT digital CMOS camera (Hamamatsu). Both microscopes use CSU-W1 SoRa spinning disk scan heads (Yokogawa), 63x oil objective (Zeiss, 1.4 NA), 2.8x relay lens (Yokogawa), and are controlled by Slidebook software (Intelligent Imaging Innovations). All Z-stack images were acquired using a 0.27 µm step size. Exposure times and power settings were dependent on the experiment but were kept consistent between replicates of the same probes and antibodies.

#### Airyscan imaging

Z-stacks for 5′–3′ smFISH distance measurements and for ribosome density estimation were acquired on an inverted Zeiss LSM 880 equipped with an Airyscan 32-element GaAsP detector and a Plan-Apochromat 63x/1.4 Oil DIC M27 objective, controlled by ZEN Black (Zeiss). Z-stacks of 20 slices were acquired at a 0.16 µm step size. Raw Airyscan data were processed in 3D in ZEN Black using automatic strength estimation (Airyscan filter strength 3.7–4.4 across channels).

### Live-cell imaging and drug treatment

Embryos were dissected from young adults in M9 buffer. Dissected embryos were mounted in M9 buffer containing 20 µm polystyrene beads (Bangs Laboratories, PS07003) and sealed with Vaseline for imaging. Inverted confocal microscopy with the same setting as described above was used to capture timelapse of single frame images at 20 °C.

Because the *C. elegans* eggshell and permeability barrier exclude small molecules (Carvalho *et al*., 2011), drugs were delivered by locally disrupting the eggshell with a pulsed laser immediately before the start of the timelapse. Embryos were mounted as above in M9 containing the drug, and 3 spots on the eggshell (anterior pole and dorsal and ventral sides) was punctured using an Ablate! photoablation system (Intelligent Imaging Innovations) at a power setting of ~150 (arbitrary units, Slidebook). Successful permeabilization was confirmed by observing diffusion of mitochondria dye TMRE into the embryo (ThermoFisher, T669). Final drug concentrations in the mounting buffer were 781.25 µg/mL puromycin (Sigma, #P8833-10MG), 600 µM harringtonine (Cayman Chemical, #15361), and 500 µg/mL cycloheximide (Sigma, #C7698-1G).

### Quantification of translation sites in fixed sample

#### Translating mRNA percentage

Only 2-cell embryos in which both blastomeres were in mitotic prophase, as judged by DAPI staining signal, were selected for quantification. smFISH and anti-ALFA or anti-HA spots were detected in 3D by custom analysis pipeline based on TrackMake7 (Ershov *et al*., 2022) in Fiji as described in (Simmons *et al*., 2026). An mRNA spot was scored as translating when an ALFA-tag or HA spot lay within 0.20 µm in xy and 0.40 µm in z. The number of mRNAs in each smFISH spot was corrected based on intensity relative to single-molecule intensity estimated from the peak of mRNA intensity distribution in the same embryo. A colocalized spot containing n ≥ 2 mRNAs was counted as f translating mRNAs (1 ≤ f ≤ n). Here f is the mean anti-ALFA intensity of colocalized n-mRNA spots relative to colocalized single-mRNA spots in the same embryo.

#### Estimation of ribosome count per mRNA

The number of ribosomes per translating mRNA was estimated from Airyscan images, in which single mature protein molecules are detected robustly across ≥3 consecutive z slices and can therefore be used as an intensity standard. For each embryo, the single-protein unit intensity was measured from anti-ALFA spots in the AB cytoplasm that do not colocalize with an mRNA spot, representing mature ZIF-1 released from the ribosome. The unit value was taken as the mode of this intensity distribution; free spots brighter than ~2.5 units were excluded, as these are predominantly translation sites whose mRNA was not paired by the detection. The distribution of unit intensities was narrow in every cell analyzed, and well separated from the background spot intensity measured in P_1_ cytoplasm, where mature ZIF-1 is essentially absent. The intensity of each translation site was then divided by the unit intensity from the same cell, measured with the same fixed 3D PSF template. Because the ALFA array is N-terminal, a ribosome displays between 0 and 12 epitopes depending on how far it has moved past the array, so a site’s intensity cannot be converted directly into a ribosome number. Instead, the distribution of ribosome number per mRNA, P(n), was estimated by fitting a forward model by maximum likelihood to the intensities of all translation sites. The model combines ribosome positions, the measured intensity spread of single proteins from the same image, background noise measured at random cytoplasmic positions, and chance colocalization of free proteins; P(n) is a zero-truncated Conway–Maxwell–Poisson distribution. Error bars are 95% confidence intervals from 200 bootstrap re-samplings of the mRNAs.

### Comparison of detection sensitivity in fixed vs live imaging

Detection sensitivity in live imaging was estimated by comparing translation-site density to that measured in fixed *12xALFA::zif-1* embryos, where single ribosomes can be detected. Live frames within the steady-state window ([9–14] min after NEBD, Fig. 4C) were used, matching the prophase stage at which fixed embryos were staged and quantified. Fixed and live samples were imaged on the same spinning-disk confocal with the same objective and acquisition settings. Live timelapses were acquired as single planes; for the fixed samples, spot counts were taken from single z slices at a matched depth.

### Measurement of 5’-3’ distance of mRNA

Samples were imaged by Airyscan as described above. 5′ and 3′ spots were paired using the 5′ spot as reference: for each 5′ spot, the nearest 3′ spot in 3D was searched within a volume of |Δz| ≤ 0.9 µm, and the pair was retained when the two spots lay within 0.2 µm in xy and 0.4 µm in xz. Because axial localization precision is substantially worse than lateral, compaction is reported as the X-Y distance between the paired spot centers, in nm. A pair was scored as translating when either the 5′ or the 3′ spot colocalized with an anti-ALFA spot under the same distance criterion, and as silent otherwise. Positions lacking detectable anti-ALFA spots contribute only silent pairs. To establish the lower limit of the measurement, control embryos were hybridized with full-length *zif-1* probes labelled in both colors (same-probe control) and processed identically.

### Estimation of ribosome elongation rate and initiation rate

#### Lag time for drug entry

Because drugs reach the embryo through a laser-permeabilized eggshell, the observed response includes a delay for the drug to enter and reach ribosomes. Puromycin releases nascent chains essentially immediately on binding, so we take the decay of translation sites after puromycin addition as a rough report of drug arrival kinetics. The mean block time was taken as the area under the normalized curve, integrated from t = 0 to 150 sec by the trapezoid rule. This value, 35 sec, was used as the lag in the harringtonine fit.

#### Elongation rate

Due to the free diffusion of translation sites in and out of imaging plane, it is not feasible to do the intensity decay curve fitting for individual sites as previously reported in mammalian cell culture with anchored mRNAs (Yan *et al*., 2016). We therefore chose a population survival rate curve fitting for the estimation of elongation rate.

After harringtonine blocks initiation, ribosomes already on an mRNA continue to elongate at a constant rate *e* and are released at the stop codon. A ribosome at a uniformly distributed position therefore remains on the mRNA at run-off time τ with probability

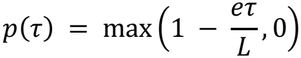

A translation site was considered visible while at least *m* = 3 ribosomes remained (based on the estimated live imaging sensitivity), so a site that carried *n* ribosomes at the block is still visible with the binomial probability

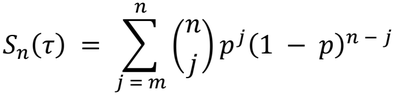

The fraction of initially visible sites that are still visible is

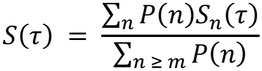

where the run-off clock starts when initiation is blocked,

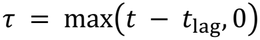

with *t* the time after harringtonine addition and *t*_lag_ = 35 sec (see above). The spot counts of each movie were normalized to their value at the reference time *t*_ref_ = 65 sec (13 frames after addition), and the model was normalized in the same way:

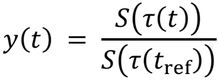

*e* was the only free parameter. It was fitted by least squares to the mean normalized curve of *n* = 4 embryos from *t*_ref_ to the end of the movies, giving *e* = 1.81 aa/s and a run-off time *T*_RO_ = *L*/*e* = 383 sec (Fig. 4G). Because the model depends on *e* and *L* only through *e*/*L*, the fitted rate scales with the assumed coding-sequence length.

#### Initiation rate

At steady state the ribosome load per mRNA is set jointly by initiation and elongation. Holding the fitted elongation rate fixed, initiation was varied in the same simulation until the simulated steady-state translation-site intensity distribution matched the measured distribution (Fig. 4I,J), giving 0.016 s^−1^, or one initiation event per 62 s.

## ACKNOWLEDGEMENTS

We thank Bin Wu for sharing protocols, Suzan Ruijtenberg for sharing strains with NbALFA transgene whose sequence information was subsequently used for the generation of NbALFA::mStayGold strain. Some strains were obtained from the Caenorhabditis Genetics Center (P40 OD010440).

We thank the Integrated Genomics Center at the Johns Hopkins School of Medicine for long-read sequencing, and the Microscope Facility at the Johns Hopkins School of Medicine for imaging support.

## AUTHOR CONTRIBUTIONS

**Qi Geng:** Conceptualization; Methodology; Software; Validation; Formal analysis; Visualization; Investigation; Data curation; Writing – original draft; Writing – review & editing. **Takeshi Yoshikawa:** Methodology; Software; Validation; Formal analysis; Investigation; Visualization. **William Zeng:** Investigation. **Geraldine Seydoux:** Conceptualization; Resources; Writing – original draft; Writing – review & editing; Supervision; Project administration; Funding acquisition.

## USE OF AI TOOLS

Anthropic models (Claude Opus 5 and 5.5) were used to develop, code, and test the analysis pipeline in FIJI. Claude models were also used to refine and generate R scripts which produced figures from the source data, edit written text, and collate source data for submission. AI tools were not used to synthesize any text or data included in this work, and the authors accept responsibility for all content.

## DATA AND CODE AVAILABILITY

All scripts for study, including the optimization of repetitive epitope array, nanopore sequencing analysis, and Fiji pipeline of spot detection and colocalization are available at https://github.com/Archie-G/celegans-translation-imaging.git.

---

**Figure S1.**
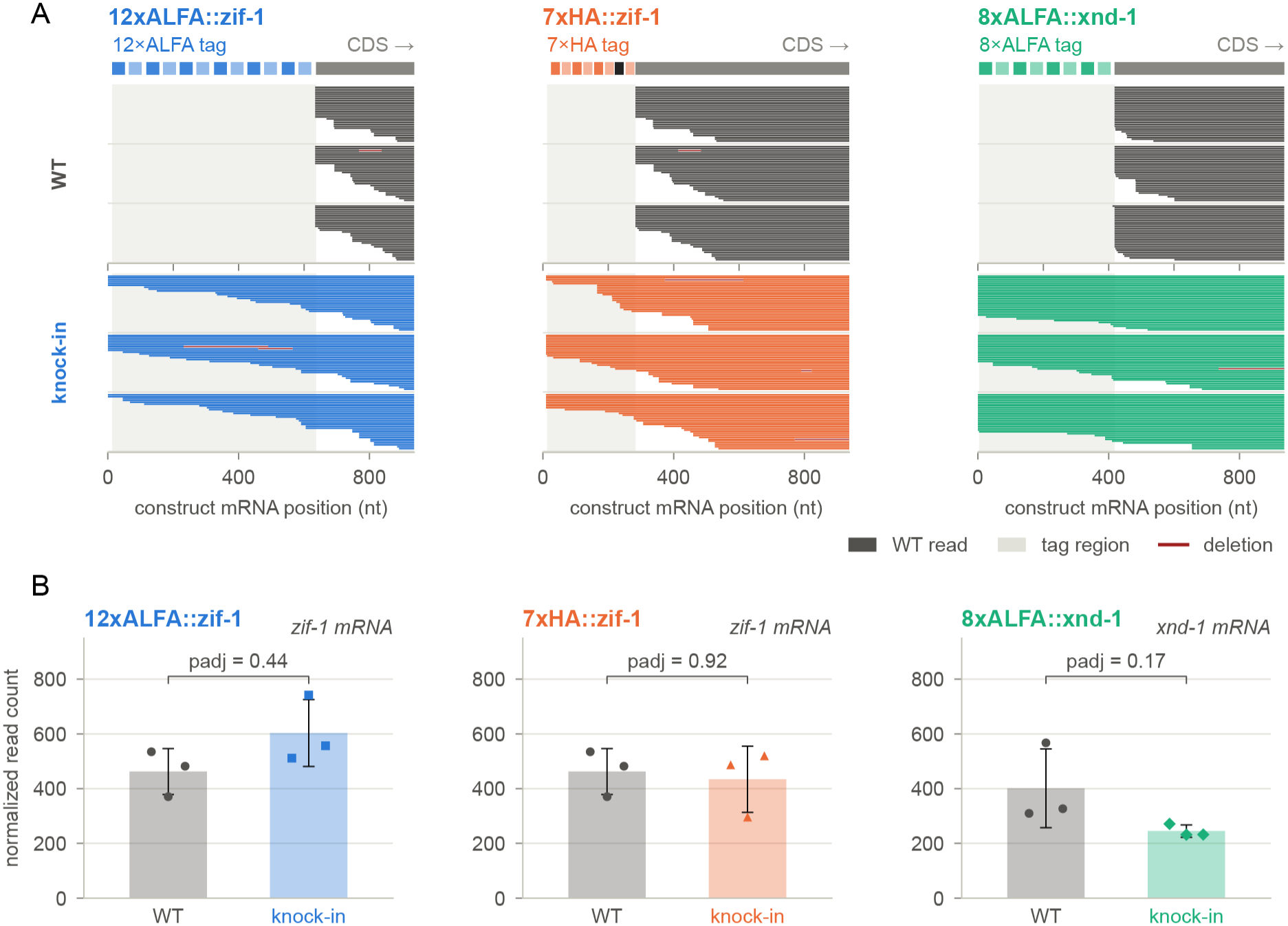
Nanopore sequencing of the tagged transcripts. (A) Graphs showing nanopore cDNA reads aligned to the 5′ region of the construct mRNA of *12xALFA::zif-1* (left), *7xHA::zif-1* (middle) and *8xALFA::xnd-1* (right). Wild-type samples (top) and knock-in samples (bottom), three biological replicates each (barcodes bc09–bc20). Each horizontal line is one read, drawn from its 5′ end to the end of the displayed window; 30 reads are shown per sample, and the number in parentheses is the total number of reads in the window for that sample. The bar above each panel shows the tag repeats (alternating shades) and the native CDS (grey); in *7xHA*, the black unit is the YPYDVRDYA variant repeat. Grey shading, tag region; dark red, deletions ≥ 20 nt within a read. (B) Graphs showing abundance of the tagged transcript (*zif-1* or *xnd-1*) in wild-type and knock-in samples. Values are normalized read counts (IsoQuant gene counts, median-of-ratios normalization across all 12 samples). Dots, biological replicates (n = 3 per group); bars, mean; error bars, SD. padj, DESeq2 adjusted p value for knock-in versus wild type. The two *zif-1* panels share the same wild-type samples.

**Figure S2.**
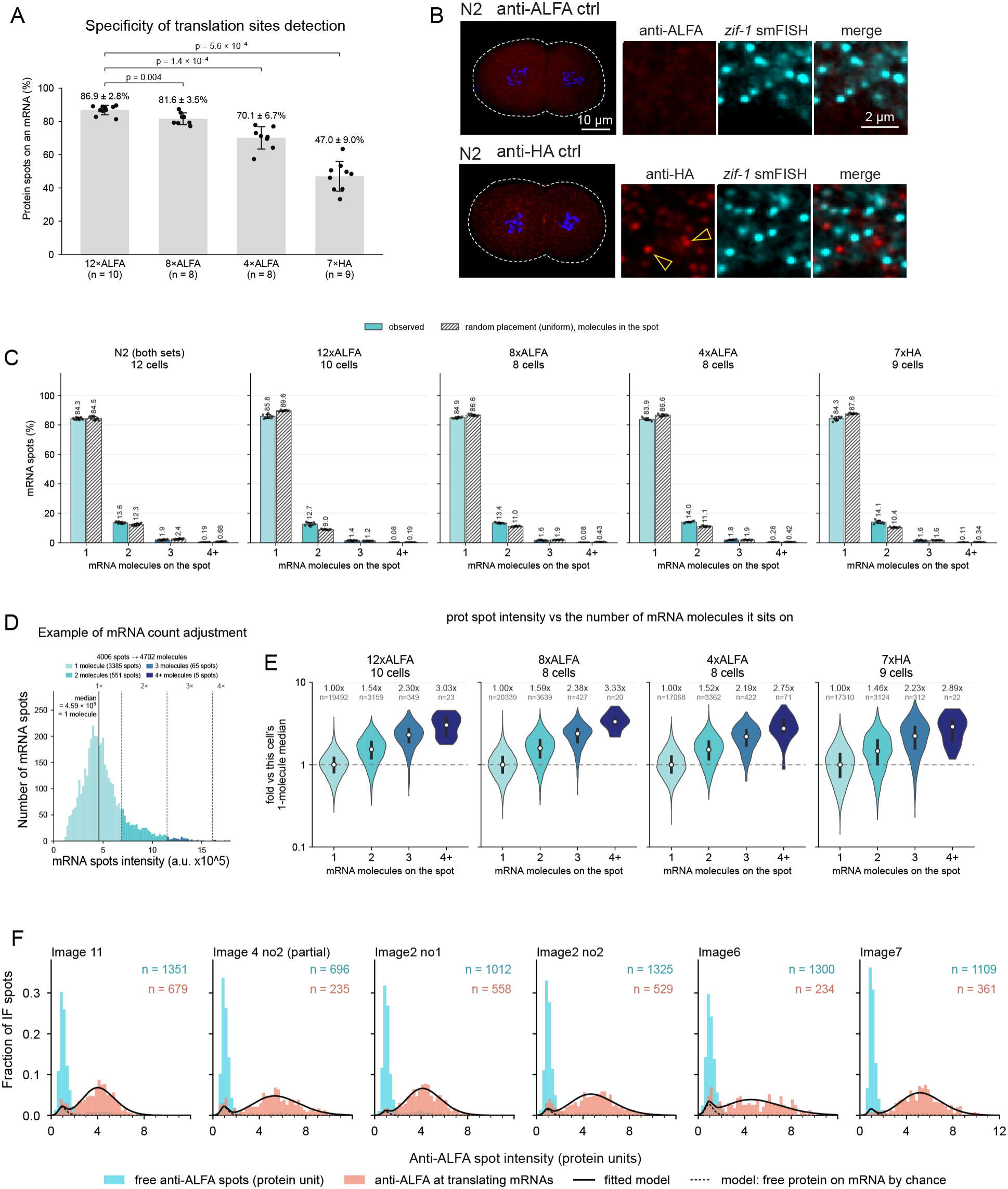
Specificity of translation-site detection, mRNA molecule counting and protein-unit calibration. (A) Graph showing percentage of protein spots (anti-ALFA or anti-HA) that colocalize with a *zif-1* mRNA spot in two-cell embryos of each tagged line. Bars, mean ± SD; dots, individual embryos (n = 10, 8, 8 and 9). Each line versus *12xALFA*, two-sided Mann–Whitney U test, Holm-corrected over three comparisons. (B) Photomicrographs showing untagged N2 two-cell embryos stained with anti-ALFA (top) or anti-HA (bottom), *zif-1* smFISH and DAPI. Enlarged regions show the antibody channel, *zif-1* smFISH and the merge. Arrowheads, anti-HA background spots. Scale bars, 10 µm and 2 µm. (C) Graphs showing number of mRNA molecules per *zif-1* smFISH spot, observed (solid bars) and expected if the same number of molecules were placed at random within each cell (hatched bars; uniform placement, counting the molecules that fall within one detected spot given the measured spot resolution). Bars, mean ± SD over cells; dots, cells; numbers above bars, mean percentage. N2, 12 cells; *12xALFA*, 10; *8xALFA*, 8; *4xALFA*, 8; *7xHA*, 9. (D) Example of the mRNA molecule-number adjustment in one embryo (N2). Histogram of *zif-1* smFISH spot intensities. The median spot intensity (solid line) is taken as one molecule, and each spot is assigned its intensity divided by the median, rounded to the nearest integer (boundaries at 1.5×, 2.5× and 3.5×; dashed lines). Bars are colored by the assigned number of molecules; 4,006 spots correspond to 4,702 molecules. (E) Graphs showing intensity of protein spots colocalized with mRNA, grouped by the number of mRNA molecules in the underlying spot, expressed as fold of the median intensity of protein spots on 1-molecule mRNA spots in the same cell (log scale). White dot, median; bar, interquartile range. Numbers above each violin, median fold and number of spots. (F) Graphs of distributions of anti-ALFA spot intensity in protein units for each of the six embryos pooled in Fig. 2E. Cyan, free anti-ALFA spots (protein unit); salmon, anti-ALFA spots at translating mRNAs; n, number of spots. Black line, fitted model; dashed line, model contribution from free protein colocalizing with an mRNA by chance.

**Figure S3.**
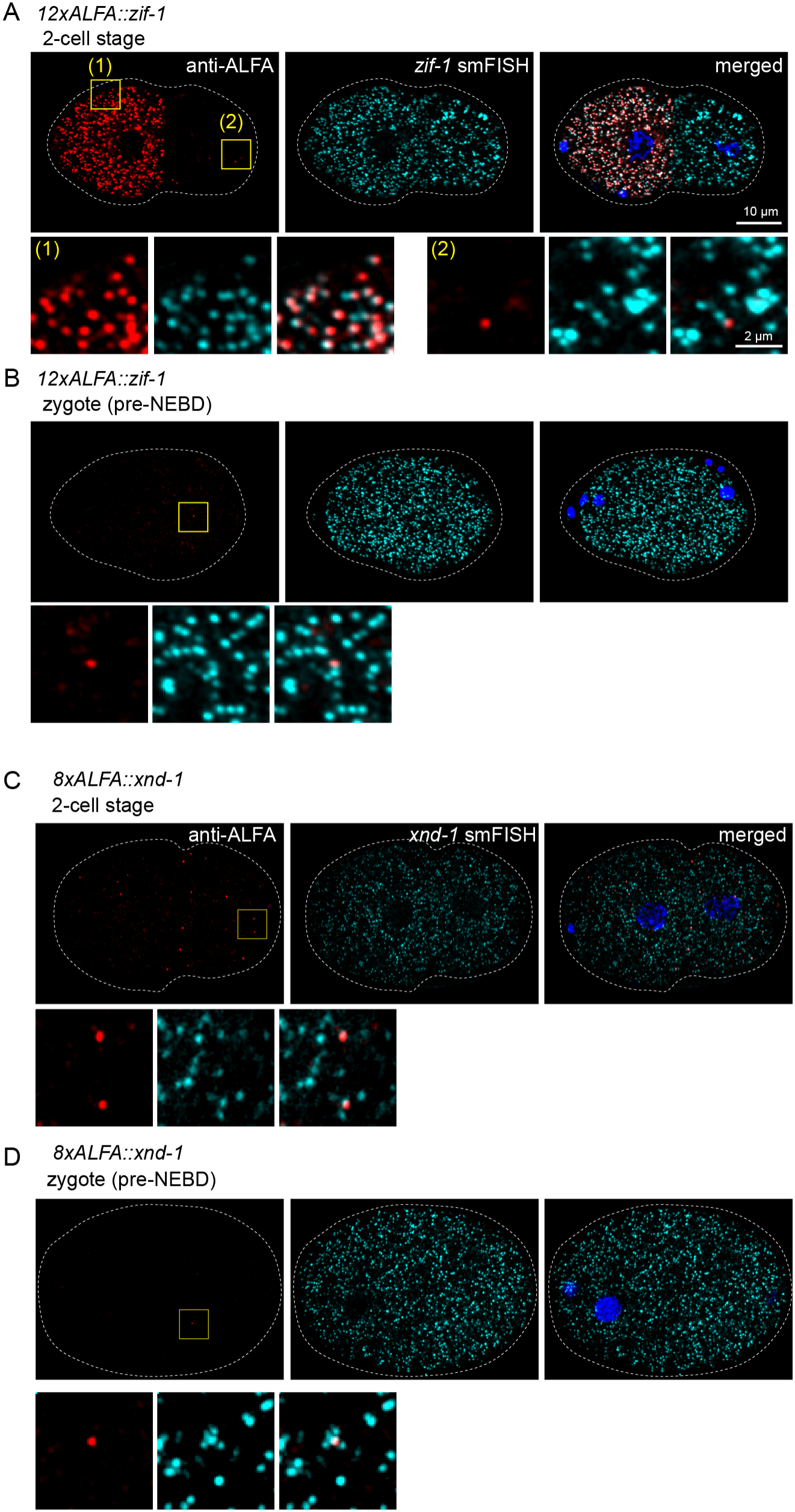
Representative images of translation sites of *zif-1* and *xnd-1* in zygotes and two-cell embryos. (A, B) Photomicrographs showing *12xALFA::zif-1* embryos at the two-cell stage (A) and at the zygote stage before NEBD (B), stained with anti-ALFA (red), *zif-1* smFISH (cyan) and DAPI (blue, merged image). Boxed regions are enlarged below; in A, box (1) lies in AB and box (2) in P_1_. (C, D) Photomicrographs showing *8xALFA::xnd-1* embryos at the two-cell stage (C) and at the zygote stage before NEBD (D), stained with anti-ALFA (red), *xnd-1* smFISH (cyan) and DAPI (blue, merged image). Boxed regions are enlarged below. Images are maximum-intensity projections of 3 µm z-stacks. Dashed lines outline the embryos. Scale bars, 10 µm and 2 µm (enlargements). Quantification is shown in Fig. 5A.

